# When Attribution Deceives: Feature Direction Reverses Across Cohorts in Urothelial Cancer Immunotherapy Prediction

**DOI:** 10.64898/2026.11.29.769938

**Authors:** Mohammad Tantour, Mark G.G. Hawkins, Maimouna T. Coulibaly

## Abstract

Transcriptomic classifiers have been proposed to predict which patients respond to immune checkpoint blockade, but their performance and interpretability across independent patient populations remain poorly characterised. We assembled three independent cohorts of patients treated with PD-1 or PD-L1 blockade for advanced urothelial carcinoma (IMvigor210, UC-GENOME, and BACI; n=386, including 119 responders), after restricting outcomes to confirmed response versus confirmed progression. Seven classifiers and two combined predictors were evaluated across five feature representations under leave-one-cohort-out validation, with every fitting step confined to the training cohorts. The pre-specified primary model reached a mean ROC-AUC of 0.639, below the 0.65-0.75 anticipated in advance; the best of 44 secondary configurations reached 0.711. Which cohort was held out mattered far more than which model was used, accounting for 60.4% of the variance in discrimination against 5.6% for choice of classifier. The gap between internal and held-out performance was not a fixed penalty either: it ranged from 0.199 to −0.069 depending on the cohort withheld. Attribution was equally cohort-dependent. Interferon-gamma response was stable throughout, ranking in the top ten features in all three cohorts and agreeing on direction in all 27 of its estimates. Most pathways were not stable: only seven of fifty agreed on direction of effect in at least 90% of estimates, and thirteen agreed on direction in between 40% and 60% of estimates. Oxidative phosphorylation and E2F targets illustrate the pattern (the first reversed direction between cohorts, the second ranked highly in only one) while both appeared important by magnitude. With one cohort there is no way to tell whether a pathway matters generally or only in that cohort.

## 1. Introduction

Bladder cancer ranks ninth in global cancer incidence and thirteenth in cancer mortality (Filho et al., 2026). Urothelial carcinoma accounts for roughly 90% of cases (National Cancer Institute, 2023; Cancer Research UK, 2025), and locally advanced or metastatic disease marks the stage range at which survival declines sharply and systemic therapy replaces surgical management (Jones et al., 2024).

Atezolizumab blocks PD-L1-mediated suppression of T-cell activation, but its effect depends on whether the tumour microenvironment permits immune reactivation. Mariathasan et al. (2018) found that non-response to atezolizumab in IMvigor210 was associated with a fibroblast TGF-beta signature restricting CD8+ T-cell infiltration, while response was associated with an inflamed T-cell-rich phenotype and higher tumour mutational burden. Objective response rates in the phase II IMvigor210 trial were 16.5% in platinum-treated patients and 23.5% in untreated cisplatin-ineligible patients (Rosenberg et al., 2016, 2024). PD-L1 testing raises those figures to 27.0% and 28.1% in PD-L1-high subgroups (Rosenberg et al., 2024), which means roughly three of every four patients selected by the approved companion diagnostic still fail to respond. In the phase III IMvigor130 trial, atezolizumab monotherapy showed no overall survival advantage over platinum-based chemotherapy in the intention-to-treat population, although the hierarchical testing design precluded formal comparison (Bamias et al., 2024). Patients who will not benefit are exposed to real risk, with pooled immune-related adverse event incidences of 44.2% for any grade and 15.7% for grade 3 or higher (Zhang et al., 2024), and lose time on an ineffective therapy.

Transcriptomic classifiers have been proposed to close this gap, and several have been published with strong reported discrimination. Two of the most widely cited, TIDE (Jiang et al., 2018) and IMPRES (Auslander et al., 2018), were developed largely in melanoma. Their transferability has since been questioned: IMPRES was the subject of a published reanalysis in the same journal reporting that it did not reproduce in independent melanoma cohorts (Carter et al., 2019), a conclusion the original authors disputed (Auslander et al., 2019). Damrauer et al. (2022) reported the pattern directly within urothelial carcinoma: an elastic net model trained on IMvigor210 reached ROC-AUC 0.84 when tested within that trial and 0.65 on the independent UC-GENOME cohort, a difference the authors attributed in part to divergent RNA sequencing chemistry.

This motivates the design of the present study. Rather than asking how well a transcriptomic model can discriminate within one trial, we ask how much discrimination survives transfer to a cohort the model has never encountered, and which biological features remain stable under that transfer. We assembled three independent cohorts of patients treated with PD-1 or PD-L1 blockade for advanced urothelial carcinoma, summarised shared gene expression into Hallmark pathway scores, and evaluated seven classifiers and two combined predictors under leave-one-cohort-out validation. Feature attribution was computed for every classifier in every validation round using several explanation methods, and biological interpretation was restricted to features that remained stable across all of them, including a check for features that appear influential by magnitude but disagree on direction between cohorts. By evaluating whether feature importance survives across independent patient populations, this study provides an empirical benchmark for cross-cohort transfer and highlights the risks of interpreting explainable AI metrics from a single cohort in isolation.

## 2. Methods

### 2.1 Cohorts

**Figure 1.**
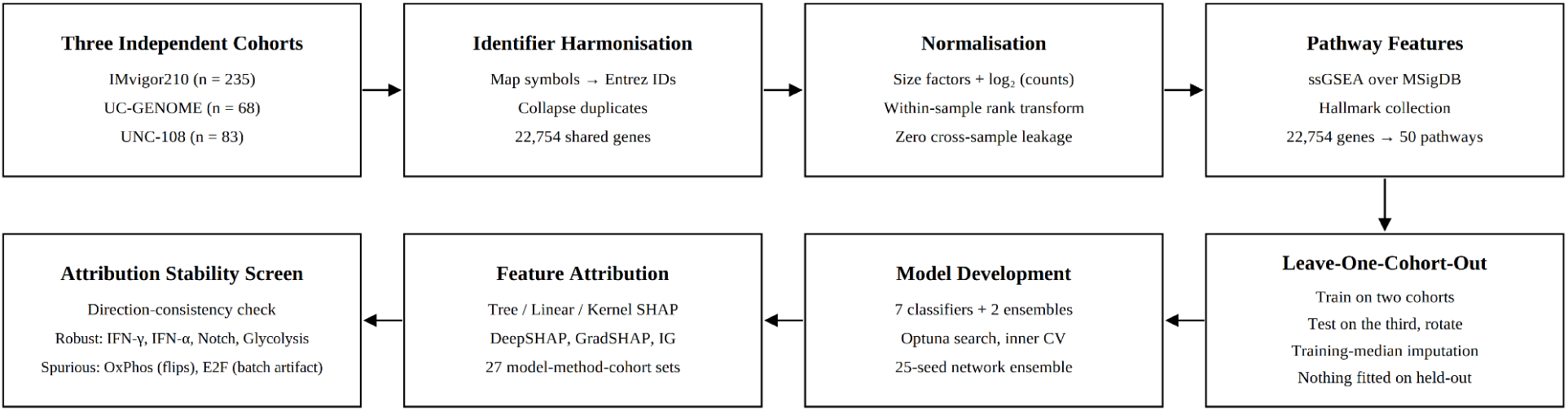
Overview of the computational and analytical workflow.

Three independent cohorts of patients with locally advanced or metastatic urothelial carcinoma treated with PD-1 or PD-L1 blockade were assembled.

IMvigor210 transcriptomic and clinical data were obtained from the IMvigor210CoreBiologies R package (Mariathasan et al., 2018). The package provides raw RNA-seq counts for 31,286 transcripts across 348 atezolizumab-treated tumour samples, together with sequencing normalisation factors (DESeq) and patient clinical metadata.

UC-GENOME data were obtained from cBioPortal under study identifier blca_bcan_hcrn_2022 (Damrauer et al., 2022). Collected by the Bladder Cancer Advocacy Network and the Hoosier Cancer Research Network, this cohort comprises real-world patients receiving various checkpoint inhibitors. Expression values are distributed on cBioPortal as median-centred z-scores following upper-quartile normalisation and log_2_-transformation.

The BACI cohort (also designated in literature and here as UNC-108) was obtained from Gene Expression Omnibus accession GSE176307 (Rose et al., 2021). Expression is distributed as Salmon transcripts-per-million (TPM) estimates indexed by HUGO Gene Nomenclature Committee (HGNC) gene symbols. Recorded checkpoint inhibitor regimens prior to outcome filtering included pembrolizumab (n=46), atezolizumab (n=33), nivolumab (n=5), durvalumab (n=2), and avelumab (n=1).

### 2.2 Outcome definition

Response was defined as confirmed Complete Response (CR) or Partial Response (PR), and non-response as confirmed Progressive Disease (PD), based on RECIST v1.1 criteria where available. Patients with Stable Disease (SD) or non-evaluable (NE) outcomes were excluded. Stable disease sits in an ambiguous gray zone between treatment benefit and failure. Clinical trials and routine community clinics evaluate disease stability on very different timelines, introducing inconsistent labels when combining cohorts. Restricting the analysis to clear responders versus progressors follows the approach established by Boll et al. (2025) across six bladder cancer cohorts. This ensures that the model evaluates true biological differences rather than inconsistencies in when hospital CT scans were performed. For IMvigor210, we used the original four-category response labels rather than the pre-packaged binary field, allowing us to cleanly isolate and exclude stable disease from true progression.

Following this restriction, the analytical set comprised 386 patients with 119 responders. Cohort composition is summarised in Table 1.

**Table 1.** Composition of the three analytical cohorts after restricting outcomes to confirmed response versus confirmed progression. ICI = immune checkpoint inhibitor; GEO = Gene Expression Omnibus.

| **Cohort** | **Source** | **Patients (***n***)** | **Responders (CR/PR)** | **Non-responders (PD)** | **Response rate** | **Primary Agent (target)** |
|---|---|---|---|---|---|---|
| IMvigor210 | IMvigor210CoreBiologies | 235 | 68 | 167 | 28.9% | Atezolizumab (anti-PD-L1) |
| UC-GENOME | cBioPortal blca_bcan_hcrn_2022 | 68 | 35 | 33 | 51.5% | Mixed ICI (PD-1 / PD-L1) |
| UNC-108 (BACI) | GEO GSE176307 | 83 | 16 | 67 | 19.3% | Pembrolizumab (anti-PD-1) |
| Total | - | 386 | 119 | 267 | 30.8% | - |

### 2.3 Identifier harmonisation and normalisation

IMvigor210 and UC-GENOME expression matrices are indexed by Entrez gene identifiers, whereas UNC-108 is annotated with HGNC symbols. Symbols were mapped to Entrez identifiers using MyGene.info, and genes sharing an identifier after mapping were collapsed by their mean. Duplicate Entrez identifiers present in the UC-GENOME matrix were collapsed the same way. Intersecting the three cohorts yielded 22,754 shared genes, which formed the feature universe for all subsequent analysis.

IMvigor210 counts were divided by the supplied DESeq size factors, then log2-transformed with a pseudocount of 1. Library sizes in this cohort span 9.8 to 95.0 million reads, and the mean absolute correlation between gene abundance and library size falls from 0.31 on raw counts to 0.10 after this correction. UNC-108 transcripts-per-million (TPM) values were log_2_-transformed with a pseudocount of 1. UC-GENOME values were used as distributed.

Because the three cohorts arrive on incompatible scales, a within-sample rank transform was applied before feature construction: genes were ranked against each other within each patient and scaled to the unit interval [0, 1]. This discards absolute magnitude and retains only the relative ordering of genes within a tumour, which transfers across sequencing platforms more reliably than scale-dependent alternatives. Per-cohort z-scoring was evaluated as a comparison but was not adopted, since it requires an entire cohort to compute standardising statistics and therefore cannot score an individual new patient.

UC-GENOME z-scores contain missing values where a gene had insufficient expression to score, affecting approximately 22% of that matrix. Within each validation round, genes missing in more than 20% of training samples were removed, and remaining missing values were imputed with the training-cohort median. The imputation value was carried unchanged to the held-out cohort.

This procedure applies to the gene-level and mean z-score pathway representations. Single-sample enrichment scores were computed once per cohort before partitioning, with missing values filled using that cohort’s own per-gene medians and without the 20% missingness filter. Because enrichment ranks genes strictly within each sample, this carries no outcome information across the train-test boundary, but it does mean the ssGSEA representation and the remaining representations handle missingness differently.

### 2.4 Pathway activity features

Univariate feature selection evaluates each gene independently, overlooking multi-gene interactions and selecting highly collinear, co-expressed features. Given the severe feature-to-sample imbalance (22,754 genes across 386 patients), single-gene filtering is prone to false-positive discoveries. Consequently, we summarised shared gene expression into curated pathway activity scores to capture coordinated biological programs.

Single-sample gene set enrichment analysis (ssGSEA; Barbie et al., 2009) was applied to the 50 MSigDB Hallmark gene sets (Liberzon et al., 2015) using gseapy with rank-based sample normalisation. The Hallmark collection was chosen for its low redundancy and broad coverage of cancer-relevant biological states. In contrast, larger collections like Reactome or Gene Ontology would inflate the feature count into thousands of overlapping terms without providing new independent information. Furthermore, because single-sample enrichment ranks genes strictly within each sample, the scoring carries no cross-patient information and can be computed prior to train-test partitioning without data leakage.

We evaluated five feature representations in total: the single-sample enrichment scores described above, together with (1) individual genes chosen by stability selection (retained in ≥ 60% of 100 bootstrap resamples); (2) simple mean z-score pathway summaries; (3) the top individual genes restricted to Hallmark pathways; and (4) a combination merging the 50 pathway scores with the 50 most stable genes. All feature selection was performed strictly within training cohorts and applied unchanged to the held-out test cohort.

Of these representations, the mean z-score summary was specified in advance as the primary feature space. Single-sample enrichment scores are reported as a secondary benchmark, and the two are distinguished by name throughout. The primary analysis uses the mean z-score summary because that is the representation specified before evaluation. The comparison between the two is reported in Section 3.3 rather than used to revise the specification.

### 2.5 Classifiers

Seven classifiers were evaluated: elastic net logistic regression, random forest (Breiman, 2001), extremely randomised trees, XGBoost (Chen & Guestrin, 2016), LightGBM (Ke et al., 2017), a support vector machine (SVM), and a tabular residual network. Class imbalance was addressed using inverse-frequency class weighting for standard classifiers and positive-class-weighted binary cross-entropy loss for the neural network.

The tabular residual network takes the features of whichever representation is being evaluated as input (50 to 300 features; Table 3). It consists of a linear stem with batch normalisation (Ioffe & Szegedy, 2015) and Gaussian error linear unit activations (GELU; Hendrycks & Gimpel, 2016), followed by residual blocks with skip connections where the block input is added to its output (He et al., 2016), terminating in a single sigmoid output neuron. Dropout (Srivastava et al., 2014) was applied within each block to regularise training. Optimisation was performed using AdamW (Loshchilov & Hutter, 2019) with cosine annealing and warm restarts. Each network was trained with early stopping monitored on a stratified internal validation split drawn from the training cohorts, and reported predictions represent the ensemble mean over 25 independently initialised networks.

Two combined predictors were also evaluated: an unweighted average of the seven base model predictions, and a stacked logistic meta-learner trained on out-of-fold base predictions from the training cohorts.

### 2.6 Validation protocol

Evaluation used leave-one-cohort-out (LOCO) cross-validation. In each of three rounds, two cohorts were pooled for training and the third was held out for evaluation. Within each round, the held-out cohort was strictly excluded from every fitting step: normalisation statistics, missing-value imputation, feature construction, hyperparameter search, probability calibration, decision-threshold selection, and meta-learner fitting were all computed on the training cohorts alone.

Hyperparameters were selected by Bayesian optimisation (Akiba et al., 2019) against five-fold stratified cross-validation within the training cohorts, with 200 trials per classifier per round. Decision thresholds were selected on out-of-fold training predictions by maximising the F1 score. Confidence intervals were obtained by bootstrap resampling of the held-out cohort with 2,000 replicates. To see which design choice drove performance, we split the total sum of squares across all 45 configurations in each of the three held-out rounds (135 results) into shares for held-out cohort, feature representation and classifier, with the remainder treated as interaction and residual variation.

Evaluating five feature representations across nine classifiers yielded 45 total combinations. To avoid post-hoc selection, the primary analysis was fixed before any held-out evaluation was run: an unweighted ensemble of the seven base classifiers, evaluated on the 50 Hallmark mean z-score pathway summaries, with an anticipated ROC-AUC between 0.65 and 0.75. We report that configuration as the primary outcome irrespective of whether other configurations performed better, and they did. The remaining 44 combinations are reported as secondary benchmarks. This specification was not deposited with an external registry and is therefore not independently verifiable; we state it because it governed how the results below are reported, not as a formal pre-registration.

As a diagnostic check, we trained a random forest to predict which cohort each sample came from, first on individual gene expression and then on the 61 immune signature scores of Damrauer et al. (2022). Because response rates varied widely across cohorts (19.3% in UNC-108 vs. 51.5% in UC-GENOME), a model evaluated on pooled random splits could achieve high accuracy simply by recognising cohort-specific technical signatures rather than true response biology. Evaluating under leave-one-cohort-out eliminates this shortcut, as cohort identity is constant within each test set. However, this diagnostic confirmed substantial technical differences between cohorts at the individual gene level, motivating the cross-cohort feature stability checks in Section 2.7.

### 2.7 Feature attribution

Attribution was computed on the Hallmark mean z-score summaries used for the primary analysis, so that explanations correspond to the pre-specified model rather than to the best-performing secondary configuration.

Shapley additive explanations (SHAP; Lundberg & Lee, 2017) were computed for every classifier in every validation round. Tree ensembles were explained with TreeSHAP (Lundberg et al., 2020), which is exact for this model class. Linear models were explained with the corresponding exact linear formulation. The support vector machine was explained with kernel SHAP using a k-means-summarised background of 25 centroids and 500 samples per instance. The residual network was explained with three independent methods: DeepSHAP, gradient SHAP, and integrated gradients with 256 integration steps, each averaged over the 25-member ensemble. All networks were held in evaluation mode during attribution so that dropout was disabled and batch normalisation used accumulated statistics.

Feature attribution magnitudes were calculated as the mean absolute Shapley value per feature, while direction of effect was determined by the sign of the correlation between feature values and their corresponding Shapley values. Because attribution was evaluated across 27 distinct model-method-cohort combinations (9 model configurations across 3 held-out rounds, comprising the six single-attribution classifiers and three attribution methods applied to the residual network; the two combined predictors were not attributed), candidate pathways had to satisfy two strict criteria to be reported as biological findings: (1) Rank consistency, requiring the pathway to rank among the top ten features across all three held-out cohorts; and (2) Directional consistency, requiring agreement on whether the pathway favoured response or resistance in at least 90% of the available estimates.

This correlation is undefined where a model assigns a feature identical attribution to every patient, which occurs when a model makes no use of that feature; such estimates were excluded, so the denominator ranges from 22 to 27 across the 50 pathways rather than being 27 throughout. Per-pathway denominators are given in Table 4. The 90% threshold is a descriptive criterion rather than a statistical test. Of the 50 pathways, 7 pass at 90%, 4 at 95%, and 10 at 85%; Table 4 gains pancreatic beta cells at 85% and loses glycolysis at 95%. Only interferon-gamma response passes at 100%. Glycolysis is the most sensitive of the four reported pathways, agreeing in 22 of 24 estimates, so a single estimate determines whether it meets the criterion. When a highly ranked pathway failed directional consistency, we investigated whether the disagreement varied with the model or with the held-out cohort.

## 3. Results

### 3.1 Cohort characteristics

The three cohorts differ substantially in size, response rate, and treatment received (Table 1). Response rates range from 19.3% in UNC-108 to 51.5% in UC-GENOME. The high figure in UC-GENOME reflects both the exclusion of stable disease and the real-world composition of that cohort, which was not assembled under trial eligibility criteria. IMvigor210 patients received atezolizumab monotherapy, UC-GENOME patients received several checkpoint inhibitors, and UNC-108 is predominantly pembrolizumab.

To check for platform and batch effects, we tested whether a classifier could identify each patient’s cohort of origin. Using individual gene expression, the three cohorts were perfectly separable (100% accuracy under both rank normalisation and per-cohort z-scoring). In contrast, using the 61 immune signatures of Damrauer et al. (2022), accuracy fell to 50.8% against a majority-class baseline of 47.1%. Summarising genes into signature scores made the cohorts much harder to tell apart, which suggests it smooths out some of the differences visible gene by gene. This also motivates evaluating models on held-out cohorts rather than pooled random splits, which would let classifiers exploit cohort-specific technical differences.

### 3.2 Cross-cohort discrimination

The pre-specified primary model gave a mean ROC-AUC of 0.639 across the three leave-one-cohort-out rounds (SD 0.099), below the 0.65-0.75 range anticipated in advance (Table 2). Of the 44 secondary configurations, the strongest was a support vector machine on single-sample enrichment scores at 0.711; the difference of 0.072 is smaller than the width of any single per-cohort confidence interval, and because all 45 were scored on the same held-out patients, we report it as the best of 45 configurations rather than as evidence that this model is superior.

**Table 2.** Per-cohort performance under leave-one-cohort-out validation for the pre-specified primary model (unweighted ensemble on Hallmark mean z-score summaries) and for the strongest of 44 secondary configurations (support vector machine on single-sample enrichment scores). Means across cohorts are unweighted, since each round constitutes one transfer experiment rather than one observation. Precision-recall AUC is not comparable across cohorts, as its baseline equals the cohort response rate; base rates are provided for reference.

| **Held-out cohort** | **n** | **Responders** | **Base rate** | **Primary ROC-AUC** | **Primary 95% CI** | **Primary PR-AUC** | **SVM ROC-AUC** | **SVM 95% CI** | **SVM PR-AUC** |
|---|---|---|---|---|---|---|---|---|---|
| IMvigor210 | 235 | 68 | 0.289 | 0.589 | 0.50 - 0.67 | 0.374 | 0.605 | 0.52 - 0.69 | 0.413 |
| UC-GENOME | 68 | 35 | 0.515 | 0.576 | 0.44 - 0.71 | 0.596 | 0.705 | 0.57 - 0.82 | 0.744 |
| UNC-108 | 83 | 16 | 0.193 | 0.753 | 0.63 - 0.86 | 0.353 | 0.822 | 0.72 - 0.90 | 0.426 |
| **Mean** | - | - | - | **0.639** | - | - | **0.711** | - | - |

On single-sample enrichment scores, the residual network ensemble and the stacked meta-learner both reached a mean ROC-AUC of 0.698, and elastic net regression reached 0.689. Per-cohort discrimination for the leading SVM model ranged widely, from 0.605 to 0.822. Notably, the 95% confidence intervals for IMvigor210 (0.52-0.69) and UNC-108 (0.72-0.90) do not overlap, suggesting that the difference between these rounds is larger than sampling variation alone would explain, although each round also changes the training set. For IMvigor210 (the largest cohort, comprising 61% of all patients) the lower confidence bound for the SVM extends to 0.52, close to chance. Conversely, while discrimination on UNC-108 was high (0.822), it rests on only 16 responders, and its precision-recall AUC (0.426) reflects modest absolute precision.

Internal cross-validated discrimination within the training cohorts ranged from 0.661 to 0.860 across models and rounds. The gap to held-out performance was not uniform. For the primary model it was 0.199 when IMvigor210 was held out and 0.121 for UC-GENOME, but −0.069 for UNC-108, where held-out discrimination exceeded internal. The same pattern held for every model examined. Internal validation did not overstate transfer by a consistent amount. How large the gap was, and whether there was a gap at all, depended on which cohort was held out. This quantifies, within a single pipeline, the generalisation drop that Damrauer et al. (2022) observed when transferring an IMvigor210-trained model to external patients.

**Figure 2.**
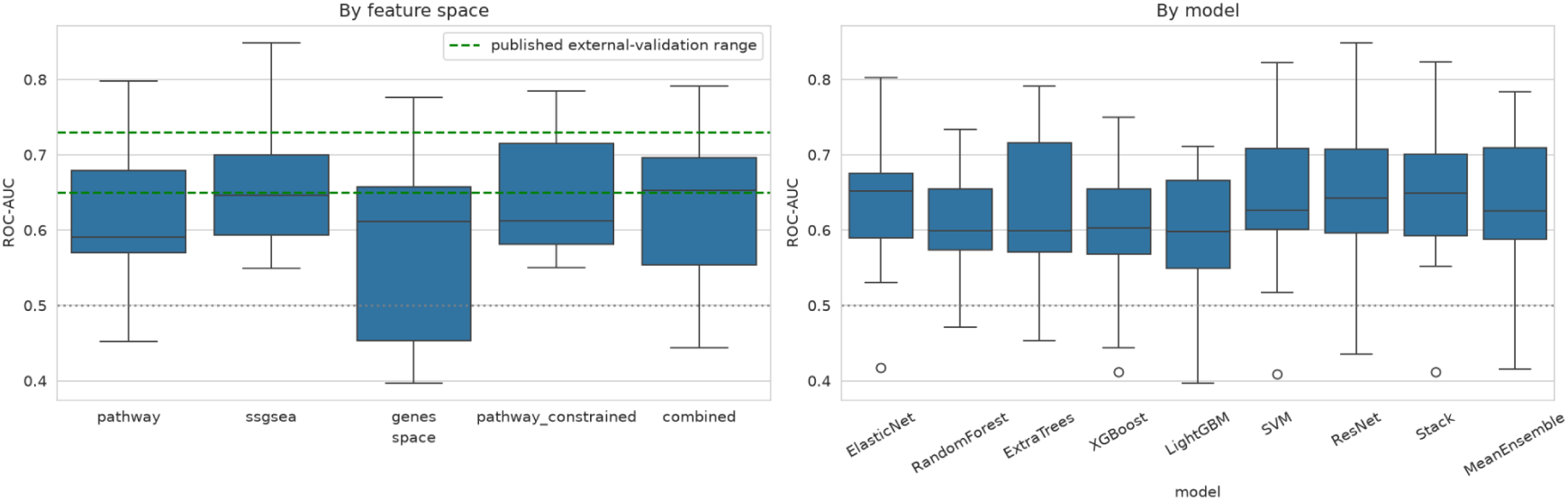
Held-out discrimination by feature representation and by classifier across the three leave-one-cohort-out rounds.

### 3.3 Feature representation and classifier effects

Pathway representations outperformed gene-level selection across all evaluated classifiers (Table 3). Single-sample enrichment scores (ssGSEA) yielded the strongest overall discrimination, followed by mean z-score pathway summaries, univariate selection restricted to pathway-annotated genes, the combined representation, and stability-selected individual genes last. Single-sample enrichment scoring outperformed the mean z-score summary for all nine predictors, by a mean of 0.043 ROC-AUC, which is consistent with the reasoning given in Section 2.4.

**Table 3.** Best mean held-out discrimination by feature representation.

| **Feature representation** | **Features** | **Best classifier** | **Mean ROC-AUC** |
|---|---|---|---|
| ssGSEA pathway scores | 50 | SVM | 0.711 |
| Mean z-score pathway summaries | 50 | SVM | 0.688 |
| Pathway-constrained genes | 300 | Residual network | 0.673 |
| Pathway scores + stable genes | 100 | Residual network | 0.652 |
| Stability-selected genes | 300 | ExtraTrees | 0.618 |

A variance decomposition across all five feature representations and nine predictors attributed 60.4% of the variance in held-out discrimination to which cohort was withheld, against 9.2% for feature representation and 5.6% for choice of classifier, with the remaining 24.8% in interaction and residual terms. The cohort effect is therefore roughly eleven times the classifier effect. Every classifier ranked UNC-108 highest and IMvigor210 lowest. Regularised linear and kernel methods also ranked above gradient-boosted trees in every feature representation, the reverse of the ordering usually reported for tabular data (Grinsztajn et al., 2022). We did not test this difference formally.

### 3.4 Feature attribution

Feature attribution was computed across all 27 combinations of classifier, explanation method, and held-out cohort (Table 4). Interferon-gamma response emerged as the most consistent predictor of benefit, ranking in the top ten features in all three held-out cohorts and across 23 of 27 combinations (mean rank 4.7). Its direction of effect was uniform across all 27 estimates (100% consistency), with elevated pathway activity consistently associated with treatment response. Interferon-alpha response also ranked among the top ten features across all three cohorts, with 96% directional consistency.

**Table 4.** Pathways ranking in the top ten across all three held-out cohorts and meeting the directional consistency criterion. Consistency is the proportion of available estimates agreeing on effect direction; denominators vary by pathway because the direction is undefined where a model assigns a feature constant attribution (see Methods 2.7).

| **Hallmark pathway** | **Cohorts in top 10** | **Combinations in top 10** | **Mean rank** | **Direction** | **Directional Consistency** |
|---|---|---|---|---|---|
| Interferon-gamma response | 3 of 3 | 23 of 27 | 4.7 | Response | 100% (27/27) |
| Interferon-alpha response | 3 of 3 | 19 of 27 | 7.7 | Response | 96% (26/27) |
| Glycolysis | 3 of 3 | 10 of 27 | 20.3 | Non-response | 92% (22/24) |
| Notch signalling | 3 of 3 | 7 of 27 | 18.4 | Non-response | 96% (24/25) |

On the resistance side, Notch signalling and glycolysis were directionally stable, agreeing on a non-response association in 96% and 92% of available estimates and reaching the top ten in at least one combination in all three cohorts. Both were nonetheless modest in magnitude, entering the top ten in only 7 and 10 of the 27 combinations (mean ranks 18.4 and 20.3), and we report them as directionally consistent rather than as prominent predictors.

Across the full set of 50 Hallmark pathways, only seven met the 90% directional consistency criterion, and of those, only the four in Table 4 also ranked in the top ten across all three cohorts. Thirteen showed direction agreement between 40% and 60%, including pathways that ranked highly by magnitude: DNA repair agreed on direction in 52% of its estimates despite reaching the top ten in 9 of 27 combinations, and UV response (up) in 56% despite reaching it in 7. Directional instability is therefore the norm in this screen rather than the exception, and the cases below are illustrative of a general pattern rather than isolated failures.

The rank criterion alone (evaluated prior to checking effect direction) identified oxidative phosphorylation as reaching the top ten in all three held-out cohorts (14 of 27 combinations, mean rank 11.8), and E2F targets as reaching it in two of three (11 of 27). WNT beta-catenin signalling also reached the top ten in all three cohorts and ranked third overall by this criterion (15 of 27, mean rank 13.0). None of the three is reported as a finding. The failure modes of oxidative phosphorylation and E2F targets are described first, followed by WNT beta-catenin signalling.

Oxidative phosphorylation exhibited 38% overall agreement toward response, a figure that appears uninformative in aggregate but masks a sharp cohort-level split. Specifically, attribution favoured non-response in 6 of 9 estimates for IMvigor210 and 8 of 9 for UNC-108, but flipped to favour response in 6 of 8 estimates for UC-GENOME. This discordance did not track model families; tree-based, linear, and kernel methods agreed within each cohort while disagreeing across cohorts. Consequently, the answer changed depending on which cohort was held out, not on which model was used. Whether this reflects a technical artifact or a genuine difference in the UC-GENOME population, which differs from the trial cohorts in treatment mix, response assessment, and a response rate of 51.5%, cannot be resolved with three cohorts. The disagreement varied with which cohort was withheld, not with the choice of model. Three cohorts cannot show why, since each round changes the training set as well as the test set. A single-cohort analysis cannot check this at all.

E2F targets displayed an even starker cohort artifact: it ranked among the top six of all 50 pathways in every one of the nine classifier and attribution-method combinations in the validation round where UC-GENOME was held out, and first in several. In contrast, it was virtually uninformative in the other two rounds, falling to ranks 21-48 in IMvigor210 and 10-40 in UNC-108. A pathway that dominates attribution in one cohort while ranking negligibly in the other two is more consistent with a cohort-specific effect than with a shared response mechanism, though we did not measure the technical variables (RNA integrity, batch, tumour purity, proliferation index) that would identify its source. These results therefore do not support E2F targets as a robust cross-cohort predictor in the present analysis, and we highlight it as a cautionary example against interpreting single-cohort explainability plots in isolation.

WNT beta-catenin signalling and the pancreatic beta cell set reached the top ten across all three cohorts but achieved directional consistency of only 81% (21 of 26 estimates) and 88% (22 of 25), falling below the 90% threshold. WNT beta-catenin signalling is notable because it ranked third overall by magnitude consensus while failing the directional check, and because its proliferative and developmental associations mirror those of E2F targets, suggesting that cell-cycle and developmental programs are particularly susceptible to cohort-level effects.

Agreement between explanation methods applied to the same model was high. DeepSHAP and gradient SHAP on the residual network shared 14 or 15 of their top 15 features in every round, with Spearman rank correlation above 0.99. Integrated gradients diverged more, which is expected given its different reference baseline. Agreement between different models was considerably lower, with pairwise rank correlations between classifiers ranging from moderate to weak.

The instability therefore reflects genuine differences in what each model learns rather than noise introduced by any particular attribution method, and it is consistent with the cohort-tracking pattern described above for oxidative phosphorylation, where the disagreement traced to which cohort a model was trained without, not to which algorithm was used.

## 4. Discussion

Interferon-gamma response emerged as the most consistently attributed feature across every classifier, explanation method and held-out cohort examined here. The biology is well established. Interferon-gamma released by activated T cells induces PD-L1 expression on tumour and host cells, so elevated interferon signalling marks a tumour in which T cells are already present and engaged and in which PD-L1 blockade has a suppressive interaction to relieve. Ayers et al. (2017) developed a T-cell-inflamed gene expression profile built on this axis and showed that it predicted pembrolizumab benefit across multiple tumour types, and the profile has since been developed into a clinical-grade assay. Interferon-alpha response, which ranked immediately behind it here, drives dendritic cell maturation and antigen cross-presentation upstream of the same T-cell priming.

Recovering this axis from 50 Hallmark pathway summaries of approximately 22,750 shared genes, without the models being directed toward it, provides evidence that the models are reading interpretable signal rather than cohort-specific artefact. It does not constitute novel biology, and we do not present it as such. Its value here is as a positive control on the pipeline. The two resistance-associated pathways are less established. High tumour glycolysis can deplete glucose in the tumour microenvironment and restrict effector T-cell function (Chang et al., 2015), which gives glycolysis a plausible mechanism, while the link between Notch signalling and checkpoint response is less direct. Since both were modest in magnitude, we treat them as hypotheses rather than findings.

The screen described in Section 3.4 also functions as a negative control, and we think it is worth discussing on its own terms rather than only as a filter applied before Table 4. Oxidative phosphorylation ranked among the most important features by magnitude in a majority of cohorts and models. In the IMvigor210 round it was ranked first by elastic net and by the residual network, second by extra trees, and third by XGBoost (Figure 5a, 5b); dominant across linear, tree-based and neural model families. A reader looking only at those panels, or at the consensus ranking in Figure 3, would reasonably conclude it belongs alongside interferon-gamma response. Breaking its direction down by a held-out cohort instead shows it flips sign between UC-GENOME and the other two cohorts, varying with the held-out cohort rather than the model. E2F targets show an even sharper version of the same failure, ranking in the top six in every method for one cohort and disappearing in the other two. Both support the broader argument made below, that the three cohorts differ in ways that reach the level of individual pathway activity, and neither would have been caught by an attribution analysis restricted to a single held-out cohort.

**Figure 3.**
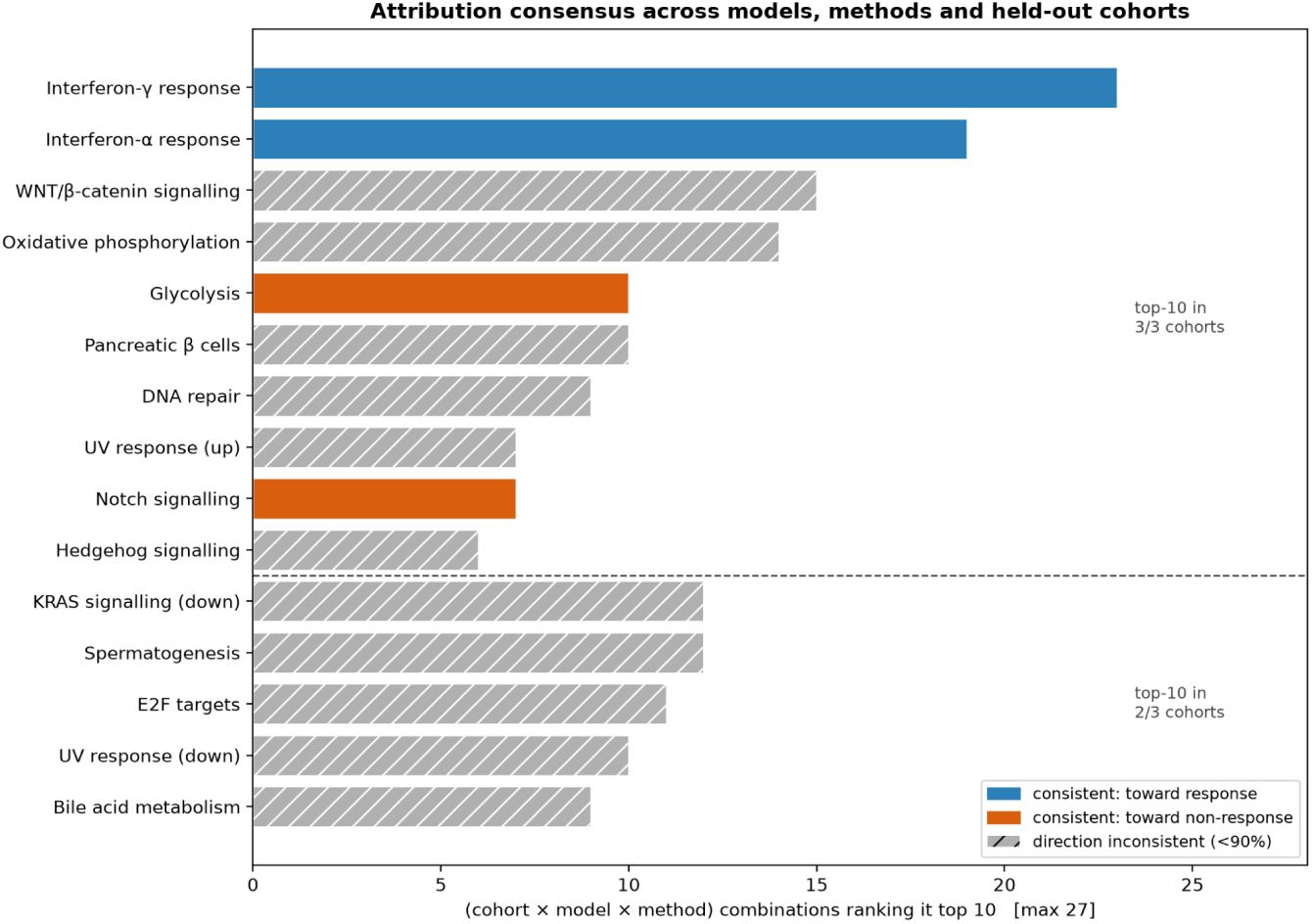
Hallmark pathways ranked by the number of (held-out cohort × model × attribution method) combinations placing them in the top ten by mean absolute attribution, out of 27. Bars are grouped by how many of the three held-out cohorts place the pathway in the top ten; the dashed rule separates groups, and bars are sorted within each. Colour indicates direction of association where that direction was consistent in at least 90% of the estimates available for that pathway; grey hatching marks pathways that ranked highly by magnitude but failed the directional criterion. Denominators for the directional check vary by pathway (22-27), as estimates are undefined where a model assigns constant attribution - see Table 4.

**Figure 4.**
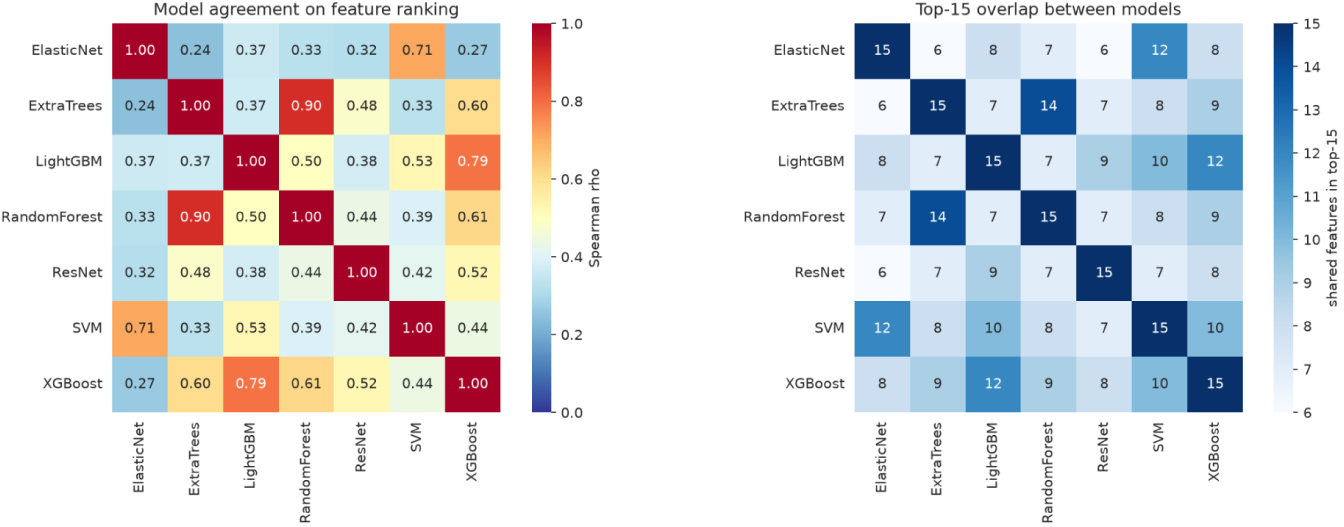
Pairwise rank correlation of feature attribution between classifiers, averaged across the three held-out cohorts.

**Figure 5a.**
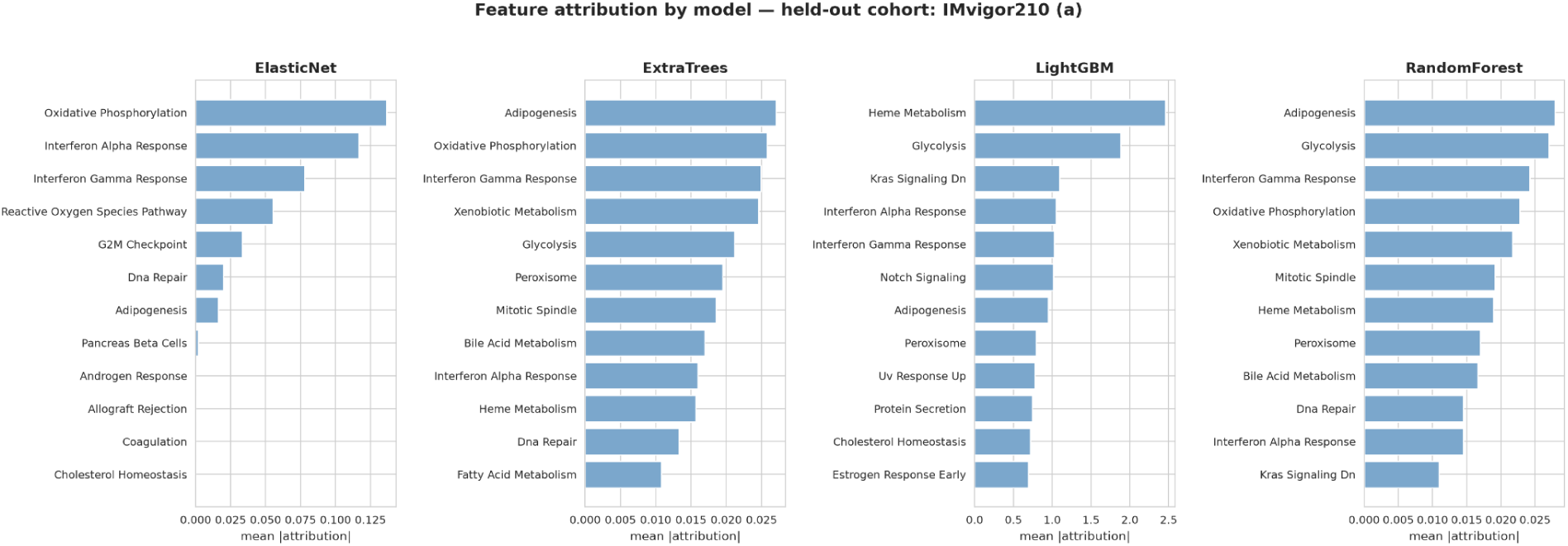
Feature attribution by classifier for the round in which IMvigor210 was held out (elastic net, extra trees, LightGBM, random forest). Direction of effect is not shown; see Table 4 and Figure 3.

**Figure 5b.**
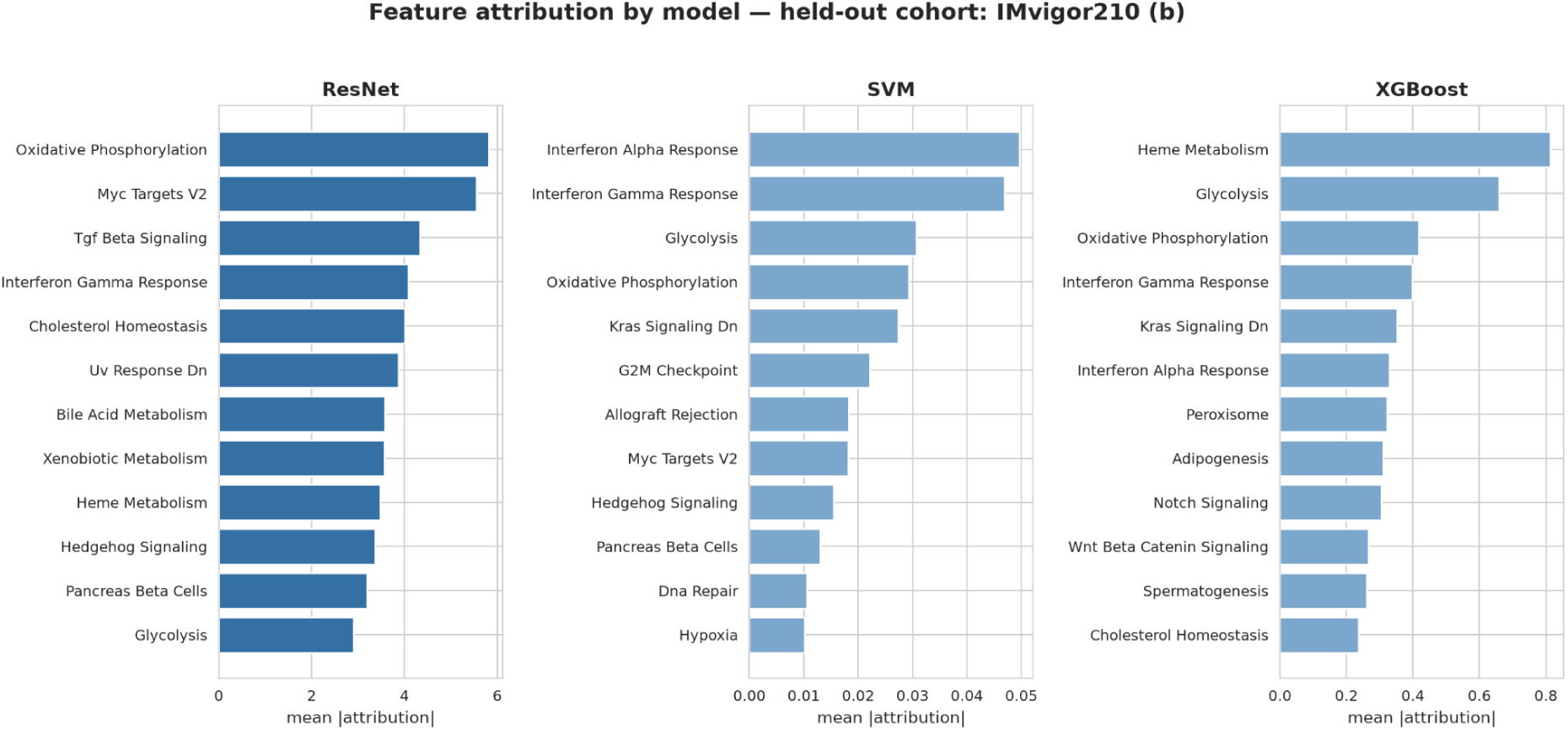
Feature attribution by classifier for the round in which IMvigor210 was held out (residual network, SVM, XGBoost), continued from Figure 5a. Direction of effect is not shown; see Table 4 and Figure 3.

Section 3.1 reported that a classifier identified a sample’s cohort of origin from signature-level scores only marginally better than the majority-class baseline, while the attribution screen shows pathway-level effects that change with the held-out cohort. These are not in conflict. The former concerns the distribution of those scores, which proved close to indistinguishable between cohorts. The latter concerns the relationship between scores and outcome, which can differ between cohorts even where the distributions themselves do not. We note the tension explicitly because the two results are easily read as contradictory.

The gene-level findings reported in earlier work on this cohort did not survive cross-cohort evaluation at the pathway level. Neither TGF-beta signalling nor DNA repair reached directional consistency across the 27 attribution estimates. Given that Mariathasan et al. (2018) identified a fibroblast TGF-beta signature as a correlate of non-response in IMvigor210 specifically, its instability here is worth noting alongside oxidative phosphorylation and E2F targets: a feature can be genuinely informative within one cohort, or can appear informative by magnitude while carrying no consistent direction, and single-cohort evaluation cannot distinguish between the two.

The performance we report is consistent with the published external-validation literature in this area, and comparison against that literature is more informative than comparison against internally validated figures. Damrauer et al. (2022) reported 0.84 within IMvigor210 and 0.65 on UC-GENOME using clinical covariates, tumour mutational burden and 61 immune signatures.

Boll et al. (2025) assembled six cohorts and 707 patients for the same disease and question, and found tumour mutational burden and APOBEC mutational signature enrichment, rather than expression signatures alone, to be the major factors associated with response. Our contribution is not a larger or better-performing classifier but an evaluation of whether the explanations of such classifiers survive transfer, which that work did not assess. The pathways failing our directional criterion would have been reported as important by any single-cohort attribution analysis.

The most consistent observation in our results is that the identity of the held-out cohort determined performance, and determined which pathways appeared informative, more than the choice of classifier or feature representation did. This pattern was uniform across Sections 3.2, 3.3 and 3.4: every classifier ranked UNC-108 highest and IMvigor210 lowest on discrimination, and the pathways that failed the directional check did so by cohort rather than by model. Several differences between the cohorts could contribute. UNC-108 is predominantly pembrolizumab rather than atezolizumab, so response biology may differ between PD-1 and PD-L1 blockade. UC-GENOME response was assessed in routine care rather than by blinded independent review under trial conditions. The cohorts used different sequencing chemistry, which Damrauer et al. (2022) identified as a likely contributor to the transfer gap they observed, and which affects the representation of intronic and non-coding transcripts differently between capture-based and total RNA protocols. The three response rates, spanning 19.3% to 51.5%, indicate that these are not merely three measurements of the same population.

For work aiming at clinical decision support, this has a practical implication beyond the headline discrimination figure. A model reported at 0.80 within a single trial cohort may deliver substantially less on a new population, and the size of that shortfall is not estimable from within-cohort validation. The same applies to biomarker discovery: a pathway or gene identified as important from a single-cohort attribution analysis, however strong its ranking, should be treated as provisional until it has been checked against at least one independent cohort, since our own results show that magnitude and direction can dissociate exactly at the point where cohorts differ.

The unresolved exchange over IMPRES illustrates the difficulty: whether a signature developed within one set of cohorts transfers to new ones has proved hard to settle retrospectively, and is more directly answered by withholding a cohort from every fitting step.

## 5. Limitations

The evidence base here is narrow in two ways that compound each other. Our total sample size is modest: IMvigor210 contributes 235 patients, but the remaining two cohorts contain fewer than 100 each, so bootstrap confidence intervals run 0.15 to 0.18 wide and few of the observed differences between models reach significance. For the primary model, the lower bound for IMvigor210 extends to 0.50, which places transcriptomic discrimination on the primary trial population close to chance. Three cohorts is also the bare minimum for leave-one-cohort-out validation, so every estimate of external transfer and every cohort-specific attribution pattern rests on a single held-out population. Additional cohorts would narrow these intervals and, more importantly, would begin to separate batch effects from genuine population differences (the distinction we could not resolve for oxidative phosphorylation and E2F targets). The datasets identified by Boll et al. (2025) and CheckMate 275, which would add 270 nivolumab-treated patients, are the obvious next additions.

Pooling across cohorts also carries clinical heterogeneity we cannot adjust away. We assume shared response biology between anti-PD-1 and anti-PD-L1 blockade, which is biologically plausible but untestable at our per-agent sample sizes. Outcome assessment differed as well: IMvigor210 applied RECIST v1.1 by blinded independent review, whereas UC-GENOME recorded response during routine care, and UC-GENOME’s 51.5% response rate is far above what either trial cohort reports. Excluding stable disease reduces label ambiguity at the phenotypic extremes without eliminating these differences, and they remain a live alternative to the technical explanation we favour for the cohort-specific attribution patterns.

Evaluating 45 model-representation configurations and screening 50 pathways across up to 27 attribution estimates each creates a search space in which strong results can appear by chance. Our safeguard was to fix the primary analysis before any held-out evaluation and report it regardless of outcome, which matters here because 20 of the 45 configurations exceeded it and the strongest reached 0.711 against the primary model’s 0.639. The directional consistency check served the same purpose for the attribution analysis, preventing pathways from being reported as biological findings on the strength of magnitude alone. That check has its own limits: it counts the sign of the correlation between a feature’s value and its attribution while ignoring the strength of that correlation, so weak unanimous agreement scores the same as strong unanimous agreement. Its denominator also varies between 22 and 27 across pathways, because the correlation is undefined wherever a model assigns a feature constant attribution. A criterion incorporating effect size would be preferable, but attribution magnitudes are not comparable across model families.

Attribution itself was computed only for the pre-specified mean z-score representation, so whether the same pathways would prove directionally stable under single-sample enrichment scoring is untested and the two representations handle missing values differently, which is a plausible contributor to the cohort-specific patterns we report.

Finally, these models use transcriptomic data alone and omit established genomic determinants of response. Tumour mutational burden and APOBEC mutational signatures were the primary correlates of response in the 707-patient meta-analysis of Boll et al. (2025), and both are largely uncorrelated with the RNA pathway scores evaluated here. Integrating mutational features with pathway-level transcriptomics is the most promising route past the ceiling we observe.

## 6. Conclusion

The pre-specified pathway-level model achieved mean ROC-AUC 0.639 across three independent cohorts of patients treated with checkpoint blockade for advanced urothelial carcinoma, evaluated so that no cohort contributed to any fitting step in the round in which it was tested; the best of 44 secondary configurations reached 0.711. Per-cohort discrimination for the primary model ranged from 0.576 to 0.753, and the difference between internal and held-out discrimination ranged from +0.199 to −0.069 depending on which cohort was withheld.

Interferon-gamma response was the most stable predictor of benefit, ranking in the top ten features in all three held-out cohorts and agreeing on direction in all 27 of its attribution estimates. Interferon-alpha response, Notch signalling and glycolysis were also directionally stable. A systematic screen of all 50 Hallmark pathways found two further sets, oxidative phosphorylation and E2F targets, that ranked highly by magnitude alone; the first failing the directional check, the second appearing in only one of three cohorts, a pattern that varied with the held-out cohort rather than the model, which we read as a caution about interpreting attribution results from any single cohort in isolation. Only seven of the fifty pathways screened held a stable direction of effect across cohorts.

Cohort identity accounted for 60.4% of the variance in held-out discrimination, against 5.6% for choice of classifier, and the same cohort effect that shaped discrimination also shaped which pathways appeared informative. Improved discrimination in this setting is therefore more likely to come from broader cohort coverage and from additional data modalities than from further model development. These findings are a proof of concept and are not a clinically deployable tool.

## Data availability

IMvigor210CoreBiologies (v1.0.1) is available at http://research-pub.gene.com/IMvigor210CoreBiologies/. UC-GENOME expression and clinical data are available through cBioPortal under study identifier blca_bcan_hcrn_2022 and via figshare at https://doi.org/10.6084/m9.figshare.19491287. The BACI cohort is available from Gene Expression Omnibus under accession GSE176307. MSigDB Hallmark gene sets are available at https://www.gsea-msigdb.org/gsea/msigdb/.

## Code availability

The analysis code is being reorganised and will be released with a future version of this preprint. All data sources are public and listed under Data availability, and the full pipeline is described in Methods.

## Ethics statement

This study is a secondary analysis of publicly available, de-identified data. No new patient data were collected, and no additional ethics approval was required.

## Author contributions

M.T. conceived the study, designed the methodology, carried out the analysis and wrote the original draft. M.G.G.H. and M.T.C. reviewed and edited the manuscript. All authors approved the final version.

## Supplementary Figures

**Figure S1a/S1b.**
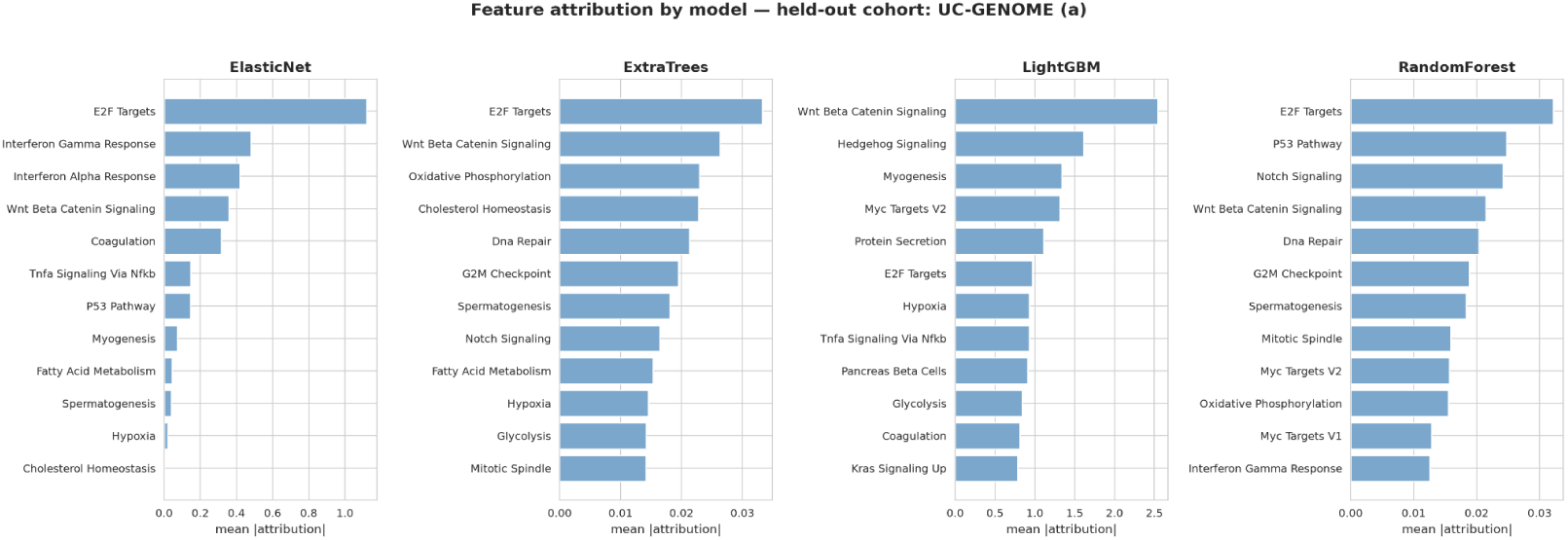
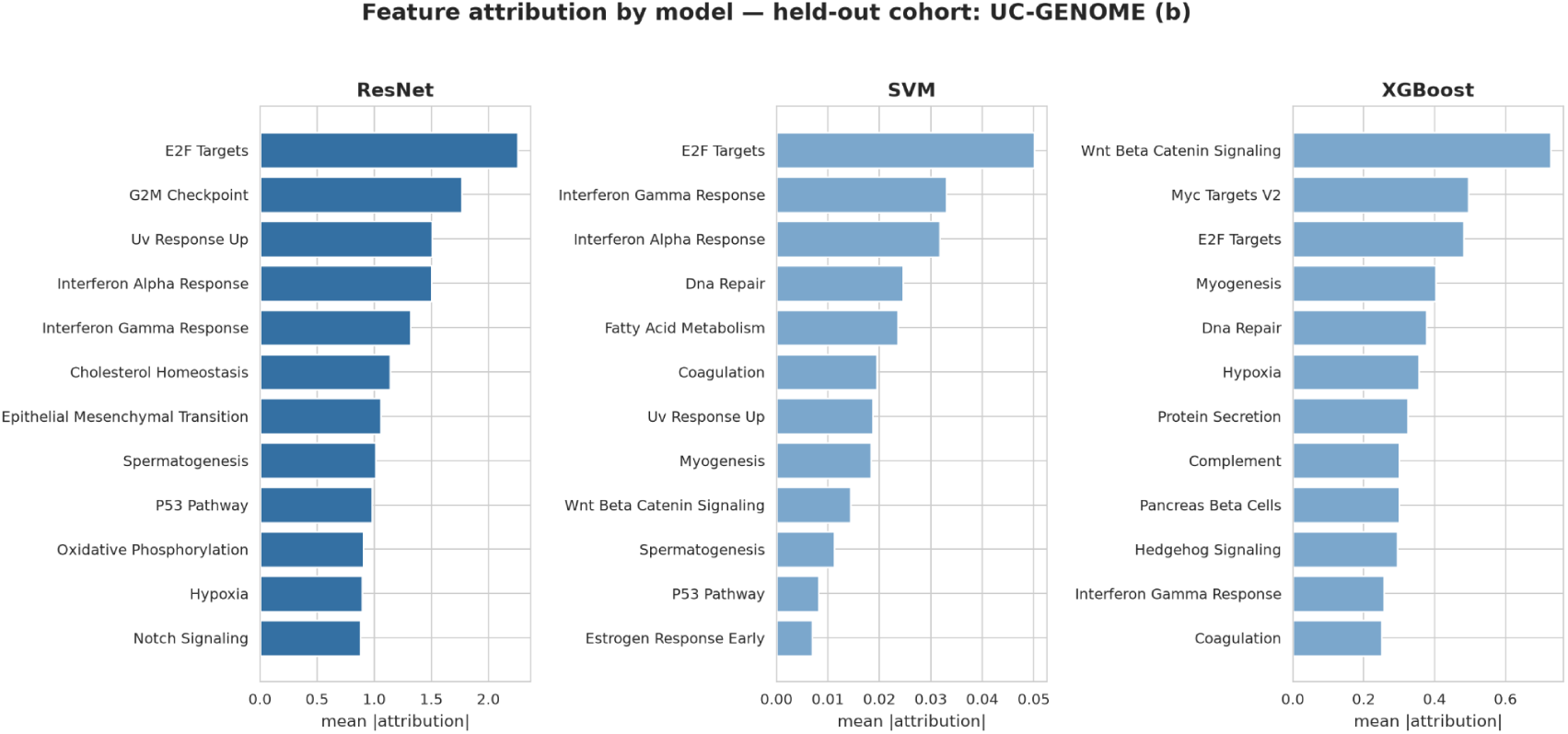
Feature attribution by classifier for the round in which UC-GENOME was held out.

**Figure S2a/S2b.**
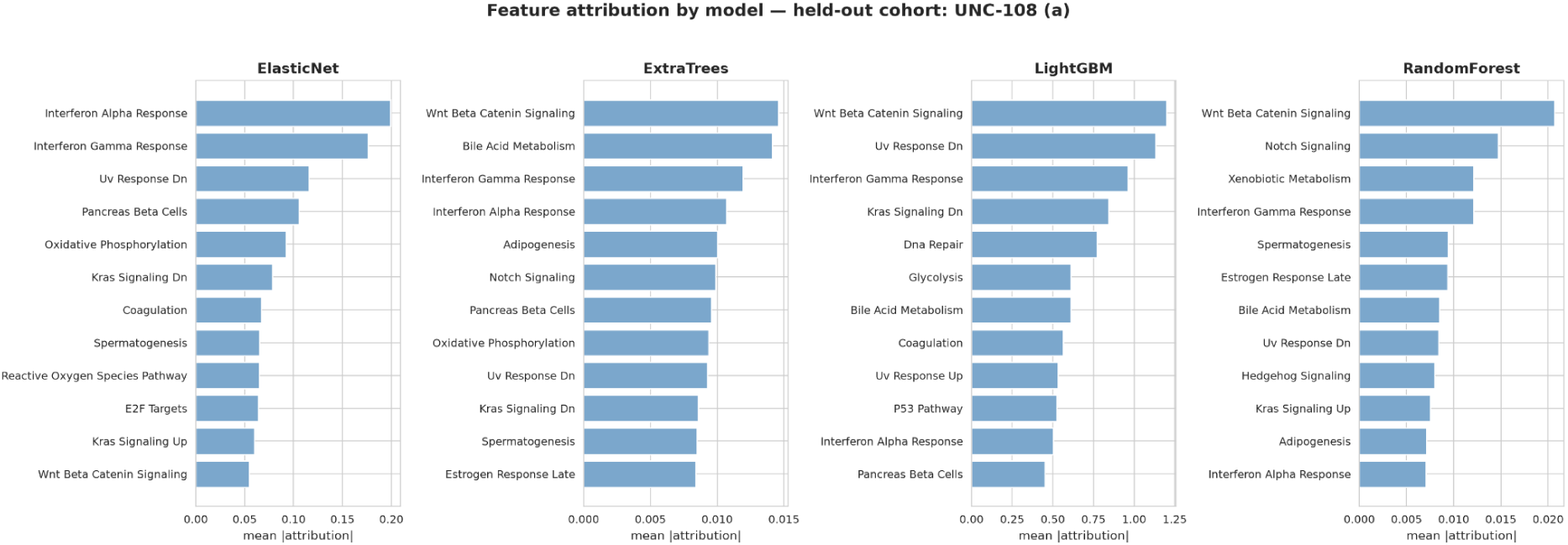
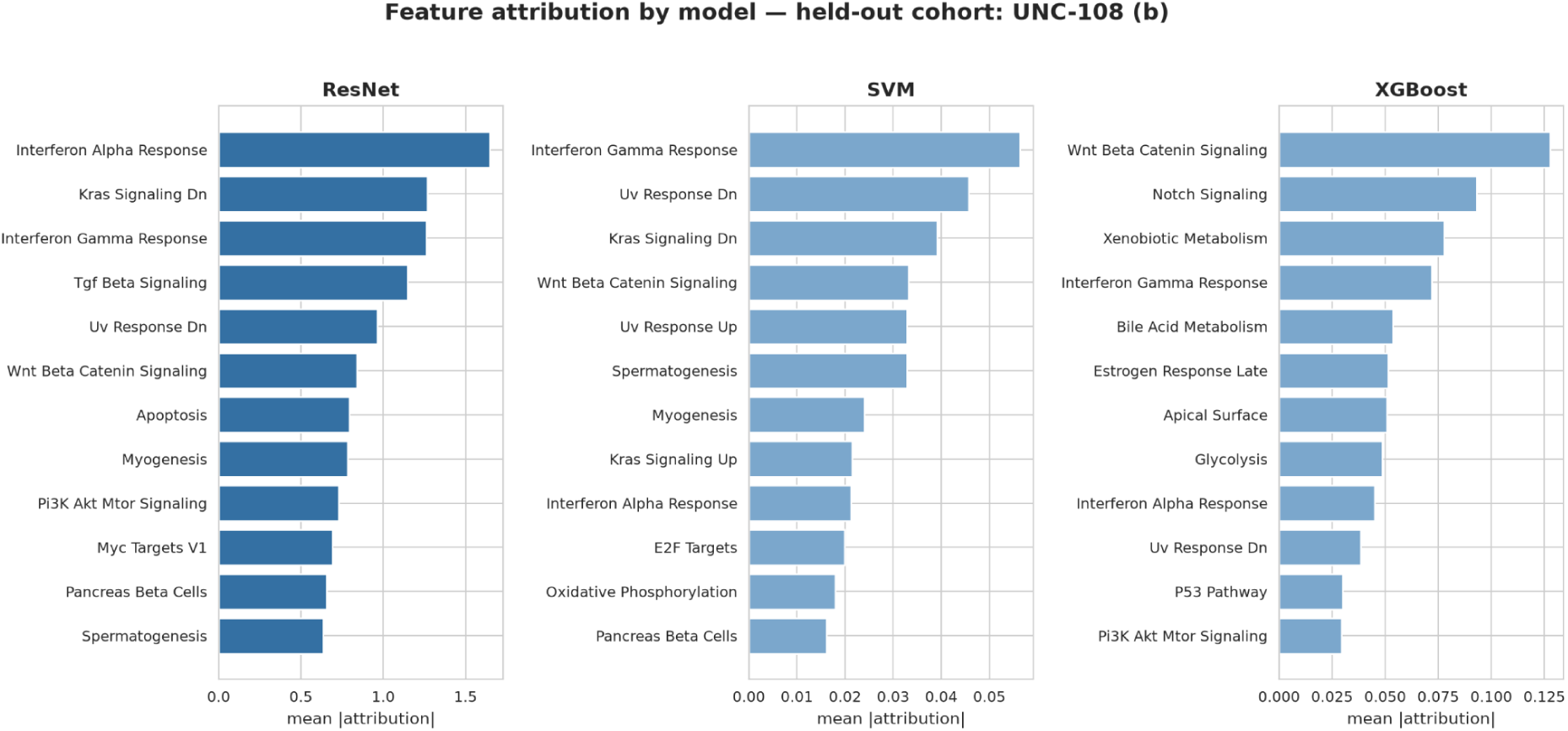
Feature attribution by classifier for the round in which UNC-108 was held out.

